# Constitutive HRAS^G12V^ activation drives age-dependent adipose remodeling and accentuates stress-associated browning in a mouse model of Costello syndrome

**DOI:** 10.64898/2026.12.23.776323

**Authors:** Miray Fidan Assfalg, Saravanakkumar Chennappan, Ion Cristian Cirstea

**Author notes:** **Correspondence:** Ion Cristian Cirstea.

## Abstract

Costello syndrome (CS) is caused by activating germline HRAS mutations and is frequently associated with impaired growth and failure to thrive, yet the contribution of adipose tissue dysfunction remains poorly understood. Using an *Hras^G12V^* mouse model of CS, we combined longitudinal monitoring of body weight and survival with age-associated structural, molecular and functional characterization of white adipose tissue (WAT). Mutant mice exhibited reduced lifespan and impaired body weight gain, accompanied by age-associated loss of inguinal and gonadal WAT and reduced adipocyte size. Molecular analyses revealed persistently reduced leptin expression, age- and sex-dependent alterations in lipid metabolism, and early transcriptional remodeling of pathways associated with adipocyte metabolism, developmental signaling and extracellular matrix organization. Skin wounding induced in CS mice a pronounced WAT browning, accompanied by adipose tissue loss, multilocular adipocytes and increased UCP1 expression. Similarly, following β3-adrenergic stimulation, CS mice exhibited more pronounced iWAT browning and increased expression of thermogenesis-associated genes. Collectively, these findings identify WAT as an important metabolic target of constitutive HRAS activation and reveal enhanced susceptibility to inducible browning, which, together with impaired adipose tissue homeostasis, may contribute to reduced adiposity and failure to thrive in CS.

## Introduction

RAS GTPases act as molecular switches that in their GTP-bound active form interact with numerous effectors, stimulating downstream pathways involved in cellular homeostasis (1–3). Somatic mutations in the classical RAS genes (*KRAS, NRAS* and *HRAS*) are among the most frequent oncogenic alterations in human cancers (4–7), with three mutational hotspots (G12, G13 and Q61) leading to constitutive RAS activation (8,9). Despite their structural similarities, the frequency and distribution of mutations differ among the three RAS genes and cancer types (10–12). In contrast, germline mutations in RAS genes and genes encoding components of the RAS/MAPK pathway cause developmental disorders collectively termed RASopathies, affecting approximately 1:1000 human births (13–16). Despite their distinct phenotypes, RASopathies share clinical features, including craniofacial dysmorphia, cardiac defects, cutaneous and musculoskeletal abnormalities, neurocognitive impairment and tumor predisposition (17–19).

CS (OMIM #218040) is caused by activating heterozygous germline mutations in the proto-oncogene *HRAS* and is characterized by short stature (HP:0004322), failure to thrive (HP:0001508), cardiac defects, coarse facial features, skin abnormalities, developmental delay and increased tumor predisposition (20–22). Impaired growth may reflect reduced growth hormone action and increased resting energy expenditure (23,24). Metabolic abnormalities also occur in Noonan syndrome with multiple lentigines (NSML) mouse models. SHP2 regulates energy homeostasis through hypothalamic leptin signaling (25), and NSML SHP2 mutations impaired adipogenesis and increased energy expenditure, with reduced body weight and adiposity rescued by MEK1/2 inhibition (26).

Energy and adipose lipid homeostasis remain poorly characterized in *Hras* mouse and zebrafish models of CS (27–29). White adipose tissue (WAT) stores excess energy as triglycerides, whereas brown adipose tissue (BAT) dissipates energy through thermogenesis (30). PPARγ and C/EBPα regulate adipocyte differentiation and adipocyte-specific gene expression (31–34), while mature adipocytes express adipokines and lipases (35,36). The role of RAS/MAPK signaling in adipogenesis is context-dependent: RAS and ERK1/2 activation can promote adipocyte differentiation (37,38), whereas ERK1/2-mediated phosphorylation inhibits PPARγ activity (39). Reduced adiposity in ERK1-deficient mice (40) and enhanced adipogenesis upon WDR76-mediated HRAS degradation (41) further illustrate this complexity. Other signaling pathways also regulate adipogenesis, with WNT/β-catenin, Hedgehog, TGFβ and retinoblastoma signaling having inhibitory effects on adipogenesis through regulation of PPARγ and C/EBPα (37). Increased resting energy expenditure in CS patients has been associated with elevated cellular basal metabolism (23,42). WAT browning can be induced by cold, diet, exercise, inflammation or β-adrenergic stimulation (43) and is characterized by multilocular lipid droplets, increased mitochondrial abundance and elevated UCP1 expression (44–47).

In this study, we show that constitutive HRAS activation drives age-associated WAT loss, transcriptional remodeling and enhanced stress-associated browning, which together may contribute to impaired body weight gain and failure to thrive in CS.

## Materials and methods

### Animal experiments

Hras*^G12V^*geo mice, carrying the *Hras* c.35G>T (p.Gly12Val) variant (RefSeq NM_008284.3, MGI:3803587), were kindly provided by Mariano Barbacid (CNIO, Spain) and have been described previously (28). The mouse line was backcrossed onto a C57BL/6 background. Animals were maintained under specific pathogen-free conditions at 22 ± 2°C under a 12 h light/12 h dark cycle with ad libitum access to food and water at the animal facility of Ulm University (TFZ). For the wound healing assay, CS mice and controls were anaesthetized using a Medetomidine/Midazolam/Fentanyl cocktail. Punches were performed on the shaved mouse back using a 6 mm puncher (90° angle) without rotations. Animals were monitored for 11 days and adipose tissue was collected for histological analyses. β3-adrenergic stimulation was performed by daily intraperitoneal injection of CL316,243 (Tocris) at 100 μg/kg body weight for seven consecutive days, as described previously. Animals were euthanized 24 h after the final injection and iWAT was collected for histological and molecular analyses. Mice were euthanized by CO₂ inhalation or cervical dislocation. All animal experiments were approved by the local animal welfare authorities: TLV Thüringen (Germany) license no. 03-015/14 and Regierungspräsidium Tübingen (Germany) license no. 1401 and performed in accordance with institutional guidelines and FELASA recommendations.

### Measurements of metabolic hormones and selected serum metabolites

Circulating metabolic and adipokine markers were quantified using BioPlex Mouse Diabetes and Leptin immunoassays (Bio-Rad Laboratories) according to the manufacturer’s instructions. Serum or plasma samples were processed using the supplied bead-based multiplex assay reagents, and fluorescence signals were acquired on a BioPlex system. Analyte concentrations were calculated from standard curves generated with the corresponding assay standards.

Plasma levels of glucose, triglycerides, cholesterol, alanine aminotransferase (ALT), and aspartate aminotransferase (AST) were determined using a Cobas clinical chemistry analyzer (Roche Diagnostics) according to the manufacturer’s protocols. Measurements were performed using the corresponding reagent kits and calibration procedures provided for the analyzer.

### RNA isolation and quantitative PCR analysis (qPCR)

Total RNA was isolated from inguinal white adipose tissue (iWAT) using TRIzol reagent (Invitrogen). Briefly, tissue was homogenized using ceramic beads in a Precellys 24 homogenizer, followed by chloroform extraction and isopropanol precipitation. RNA pellets were washed with 75% ethanol and resuspended in RNase-free water. cDNA was synthesized using the High-Capacity cDNA Reverse Transcription Kit (Applied Biosystems). Quantitative PCR was performed using Platinum SYBR Green Master Mix (Invitrogen) on a ViiA™7 Real-Time PCR System (Applied Biosystems). Relative gene expression was calculated using the ΔΔCT method with *Hprt* and *Tbp* as reference genes.

**Table 1.**
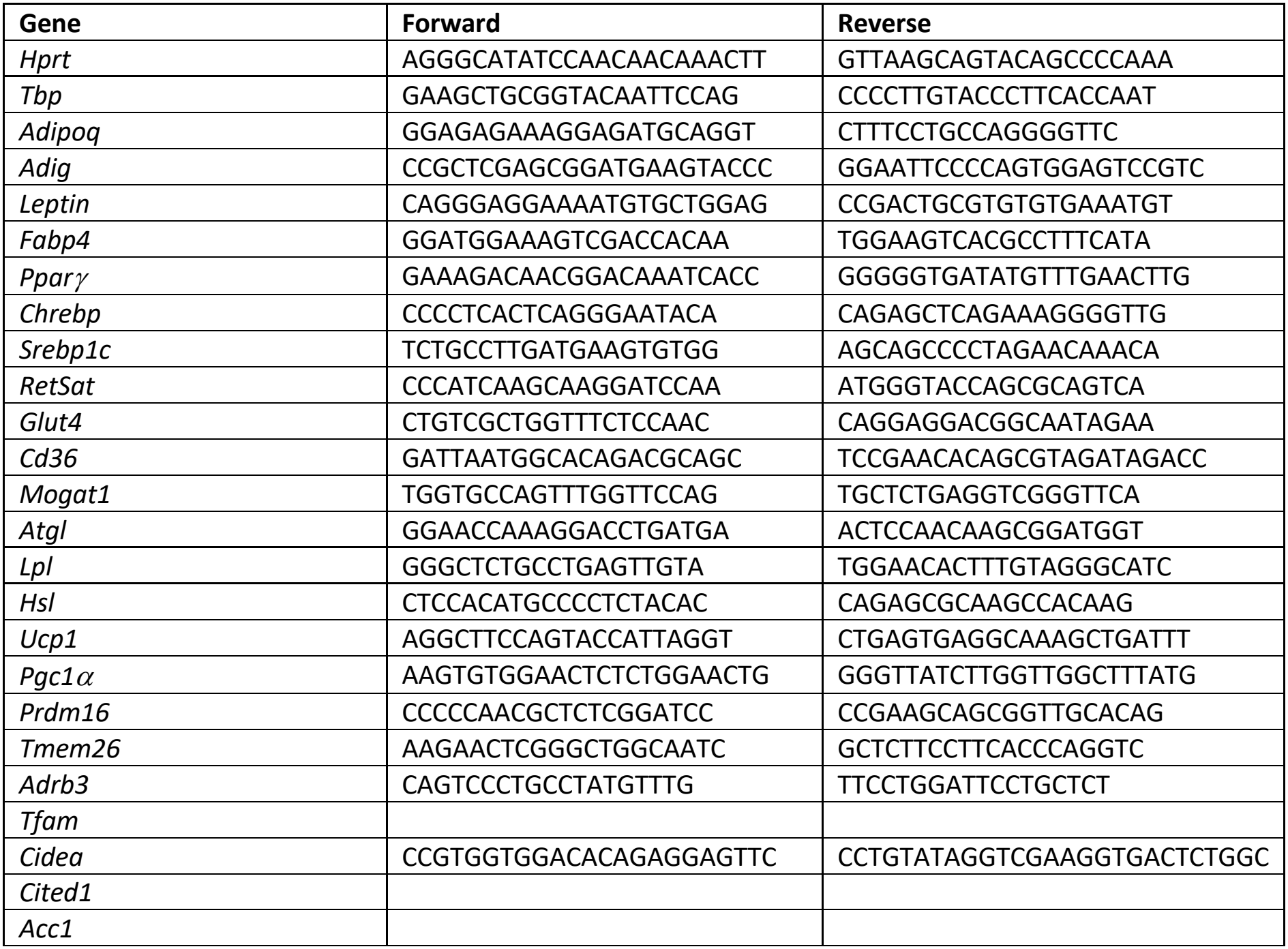
Sequences of qPCR primers used in the study.

### Histological analyses

#### Haematoxylin and Eosin Staining (H&E)

Paraffin-embedded tissues were sectioned (5 μm), deparaffinized, rehydrated and stained with hematoxylin and eosin using standard procedures. Images were acquired using a Zeiss Axio Imager Z2 (Zeiss) microscope equipped with a color camera and Zen2 (version 2.0.0.0) software.

#### Immunohistochemistry

Following antigen retrieval in citrate buffer, endogenous peroxidase activity was quenched with 3 % H₂O₂. Sections were blocked with goat serum and incubated overnight at 4°C with anti-UCP1 antibody (Abcam, ab10983), followed by HRP-conjugated secondary antibody and detection using the VECTASTAIN Elite ABC Kit and ImmPACT DAB substrate (Vector Laboratories). Nuclei were counterstained with hematoxylin and images acquired using an Olympus BX41 microscope.

#### Measurement of adipocyte size

Adipocyte area was quantified from H&E-stained iWAT sections using the Adiposoft plugin (ImageJ v1.49j10). Fifteen to twenty randomly selected fields (20× objective) per animal were analyzed (n = 4 mice/genotype). Adipocyte size distributions were calculated as percentage frequency and plotted using GraphPad Prism 5.

### RNA sequencing and bioinformatic analyses

Inguinal white adipose tissue (iWAT) was collected from 3-month-old female mice maintained under standard housing conditions. Total RNA was isolated as described above, RNA concentration and purity were assessed spectrophotometrically, and RNA integrity was evaluated using an Agilent 2100 Bioanalyzer. Only samples of sufficient quality were submitted for Novogene RNA sequencing service, with RNA quality additionally verified by Novogene prior to library preparation, sequencing and primary data processing. Principal component analysis (PCA) and pairwise Pearson correlation analysis were performed on variance-stabilized counts from all eight sequenced samples (four per genotype). Two samples (one +/+ and one KI/KI) showed the greatest separation from their respective genotype-matched replicates in the PC1-PC2 plane and were excluded from subsequent analyses. PCA was repeated on the remaining six samples (three biological replicates per genotype) (Supplementary Figure 9). Gene expression values were derived from mapped sequencing reads, and differential gene expression analysis was performed between CS and WT iWAT samples. Significantly altered genes were subsequently subjected to functional annotation and pathway enrichment analyses.

Differential gene expression was calculated in R (version 4.5.1.) with DESeq2 (version 1.48.2) (Love et al., 2014) using raw counts of three biological replicates per genotype. Genes with at least 10 counts in at least three samples were retained. Genes were tested with the Wald test with WT as references, p values were adjusted by the Benjamini-Hochberg method, and genes with an adjusted p value < 0.05 were considered differentially expressed. For visualization, counts were variance-stabilizing transformed, and heatmaps show row-scaled values. Gene set enrichment anaylsis (GSEA) was performed with with clusterProfiler (version 4.16.0) (52) on all tested genes ranked by the DESeq2 Wald statistic. The following gene sets were analyzed: the MSigDB mouse Hallmark collection (MH; msigdbr version 26.1.1), KEGG pathways, WikiPathways, and Gene Ontology terms for biological process, cellular component and molecular function (org.Mm.eg.db and GO.db version 3.21.0). Gene sets with a Benjamini-Hochberg adjusted P value < 0.05 were considered significantly enriched, and redundant GO terms were reduced with the simplify function (similarity cutoff 0.7). A positive normalized enrichment score (NES) indicates enrichment in CS iWAT, and a negative NES indicates enrichment in WT iWAT. Heatmaps of selected gene sets show the leading-edge genes and were generated with ggplot2 (version 4.0.3), pheatmap (version 1.0.13), enrichplot (version 1.28.4) and pathview (version 1.48.0).

Relative cell-type proportions were estimated using CIBERSORTx (53) with a custom signature matrix generated from the mouse white adipose tissue single-nucleus RNA-seq atlas (54,55). Nuclei from inguinal adipose tissue of chow-fed mice of both sexes were selected, excluding cell types represented by fewer than 50 nuclei and randomly sampling up to 60 nuclei per cell type. The resulting reference comprised 1916 nuclei and 15426 genes, yielding a signature matrix of 6150 genes across 32 cell types. Bulk RNA-seq expression values were converted from FPKM to TPM and deconvoluted in relative mode using S-mode batch correction, with quantile normalization disabled and 100 permutations. All samples passed the deconvolution significance test (P < 0.01, Pearson r = 0.69–0.84). Estimated fractions were aggregated into ten major cell populations and compared between genotypes using two-sided Welch’s t-tests (n = 3 per genotype). Given the exploratory nature of the analysis, P values were not adjusted for multiple comparisons.

### Statistical analyses

Quantitative experimental data were expressed as mean ± standard deviation and unpaired t-tail was used to determine statistical significance of the difference between or among groups in different setups. p values were set at *p<0.05, **p<0.01, ***p<0.001 and **** p < 0.0001. Unless otherwise specified, statistical analyses and graphical representations were performed using GraphPad Prism versions 9 and 10. Survival distributions were compared separately for each sex using the log-rank (Mantel-Cox) test. Statistical procedures specific to RNA sequencing, gene set enrichment and transcriptomic deconvolution are described in the respective sections above.

## Results

### Constitutive HRAS^G12V^ activation reduces adipose tissue mass and adipocyte size in Costello syndrome mice

To assess the long-term consequences of constitutive HRAS^G12V^ activation, wild type (+/+) and homozygous *Hras* knock-in (KI/KI) mice of both sexes were monitored for up to approximately 900-1000 days. CS mice exhibited reduced lifespan and median survival was reduced from 768 to 411 days in females and from 895 to 597 days in males (both P < 0.0001; Figure 1A). Female CS mice gained body weight with age but remained lighter than WT controls, whereas male CS mice exhibited little overall weight gain and persistently lower body weight throughout the observation period (Figure 1B). Assessment of aged cohorts revealed significantly reduced body weight and relative inguinal (iWAT) and gonadal (gWAT) white adipose tissue mass in 18-month-old female and 18-22-month-old male KI/KI mice (Figure 1C). Consistently, gross anatomical inspection of 15-month-old female mice previously used to investigate the cellular mechanisms of bone loss (56) revealed a marked reduction in subcutaneous fat depots (Figure 1D). Quantification of adipocyte size in iWAT from these mice revealed a pronounced shift towards smaller adipocytes, predominantly below 2000 µm², and a reduced proportion of large adipocytes (> 4000 µm²) compared with age-matched controls (Figure 1E-F). In contrast, qualitative histological assessment of 5-month-old female CS mice did not reveal an apparent reduction in adipocyte size (Supplementary Figure 3A). Among the circulating metabolic hormones examined, leptin was the only hormone showing a consistent trend towards reduced plasma levels in 5- and 15-month-old CS mice (Supplementary Figure 1). Notably, circulating ghrelin levels were significantly elevated in both 3- and 18-month-old CS mice (Supplementary Figure 1). Circulating glucose and hepatic enzyme (ALT and AST) levels remained unchanged, whereas triglycerides were elevated in 15-month-old CS mice and cholesterol levels were reduced in 3-month-old animals (Supplementary Figure 2).

**Figure 1.**
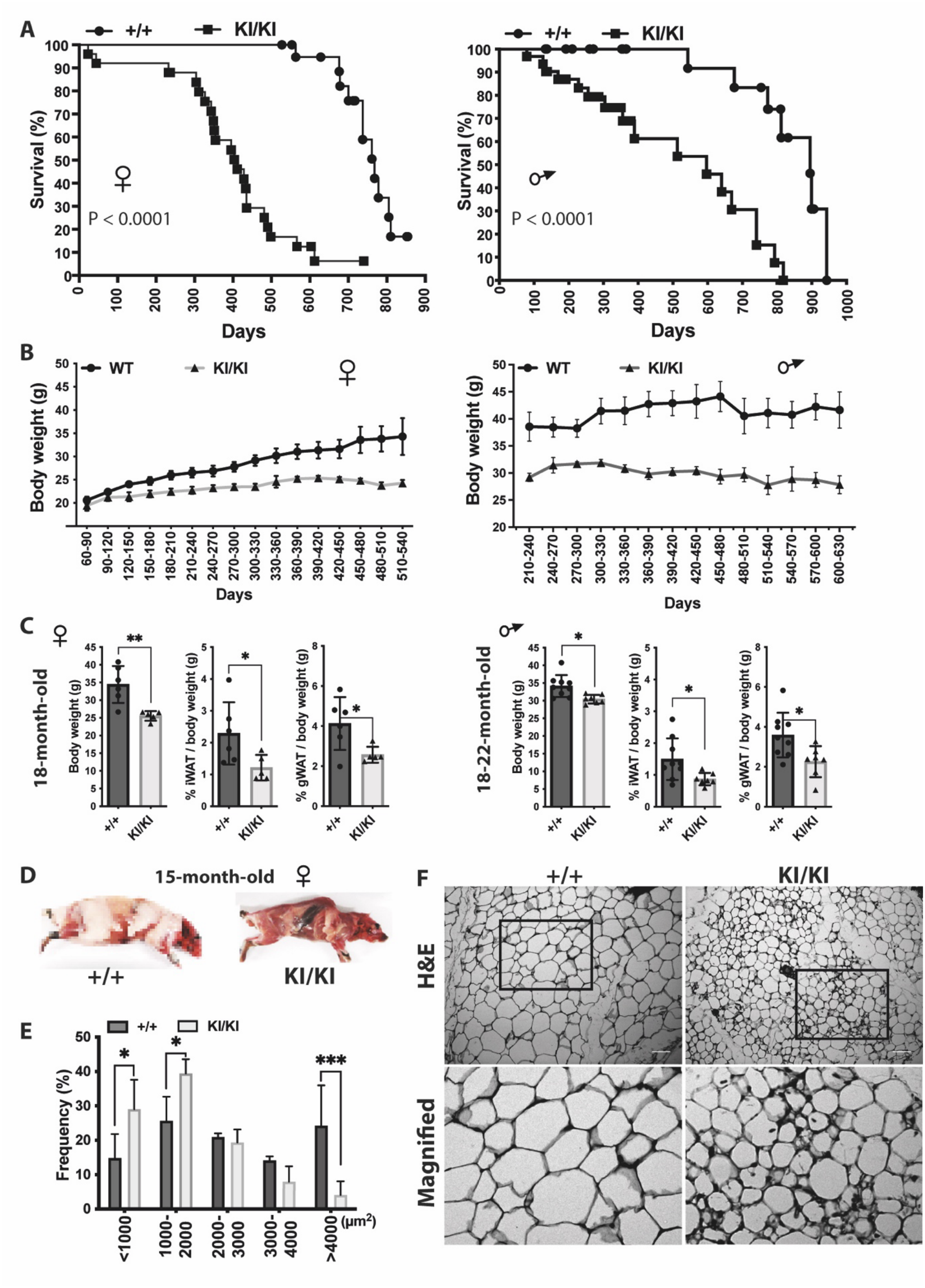
Constitutive HRAS activation reduces body weight gain and adipose tissue mass in CS *Hras^G12V^* mice. **(A)** Kaplan-Meier survival curves of wild-type (+/+) and homozygous *Hras^G12V^* (KI/KI) mice (females n = 21-25, males n = 27-31). Survival curves were compared using the log-rank (Mantel-Cox) test. **(B)** Longitudinal body weight measurements in female (+/+, n = 5–13; KI/KI, n = 8–16) and male (+/+, n = 3-9; KI/KI, n = 2-9) mice. Data are presented as mean ± SEM. **(C)** Body weight and inguinal (iWAT) and gonadal (gWAT) adipose tissue mass in 18-month-old female (n=5-6) and 18-22-month-old male (n=7-9). **(D)** Representative images of skinned 15-month-old females. **(E)** iWAT adipocyte area distribution in 15-month-old females (15-20 fields per animal, 20× magnification, Adiposoft/ImageJ; n=4 per genotype; mean ± SD)**. (F)** Representative H&E-stained sections of iWAT from 15-month-old females. Unpaired two-tailed t-test. *p<0.05; **p<0.01; ***p<0.001.

### Longitudinal remodeling of metabolic gene expression in iWAT tissue of CS mice

To investigate the molecular consequences of constitutive HRAS^G12V^ activation, we analyzed the expression of genes involved in adipocyte endocrine function, metabolic regulation, lipid uptake, storage and mobilization in female and male CS mice across multiple ages (Figure 2A and Supplementary Figure 4).

**Figure 2.**
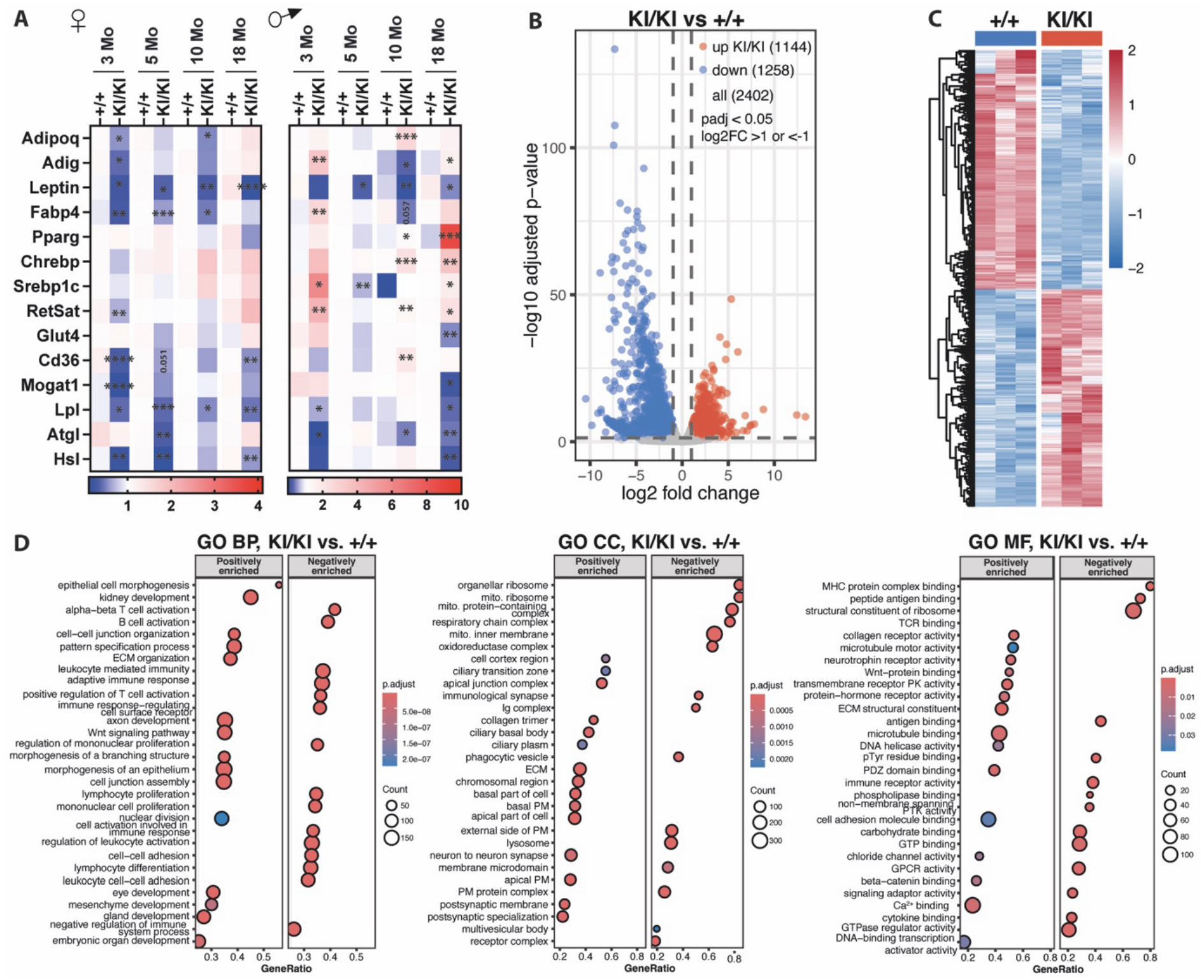
Age- and sex-dependent remodeling of metabolic gene expression in the inguinal white adipose tissue (iWAT) of CS mice. **(A)** qPCR analysis of iWAT from 3-, 5-, 10- and 18-month-old female and male mice. Expression was normalized to Hprt and Tbp and expressed relative to age- and sex-matched wild-type controls (bar graphs and statistical analyses in Supplementary Figure 4). **(B)** Volcano plot of differentially expressed genes in 3-month-old female KI/KI versus +/+ iWAT (red, upregulated; blue, downregulated). **(C)** Hierarchical clustering and heatmap of differentially expressed genes (Z-scores). **(D)** Gene Ontology enrichment of selected biological processes, cellular components and molecular functions (dot size, gene count; color, adjusted P-value).

In females, expression of several adipocyte endocrine markers (57,58) was altered. *Lep* was consistently downregulated across all age groups, whereas *Adipoq* was reduced at 3 and 10 months, *Adig* at 3 months, and *Fabp4* at 3, 5 and 10 months. No significant alterations were detected in the expression of the major transcriptional regulators *Pparγ*, *Chrebp* and *Srebp1c*. Retinol saturase (*RetSat*), a regulator of adipocyte differentiation and lipid metabolism (51–53), was reduced at 3 months, as were the fatty acid transporter *Cd36* (62) and the triglyceride synthesis enzyme *Mogat1* (63), whereas *Glut4*, a mediator of insulin-dependent glucose uptake (64), remained unchanged. Genes regulating lipid mobilization (65) exhibited more persistent alterations, with *Lpl* downregulated across all ages, *Atgl* at 5 months and *Hsl* at all ages except 10 months. In males, *Lep* expression was consistently reduced, reaching statistical significance at 5, 10 and 18 months. In contrast to females, *Adipoq* was upregulated at 10 months, *Adig* was increased at 3 and 18 months but reduced at 10 months, and *Fabp4* was increased at 3 months. *Pparγ* and *Chrebp* expression increased with age, reaching significance at 10 and 18 months, whereas *Srebp1c* was upregulated at 3 and 10 months, but downregulated at 5 months. *RetSat* expression was elevated at 3, 10 and 18 months, with additional sex-dependent differences observed for *Cd36*, *Mogat1* and *Glut4*. Genes regulating lipid mobilization largely resembled the female phenotype, with reduced expression of *Lpl*, *Atgl* and *Hsl* in selected age groups. Across ages and sexes, *Lep* showed the most consistent reduction.

### Transcriptomic profiling of CS iWAT reveals altered developmental signaling, extracellular matrix organization and adipocyte metabolic signatures

Bulk RNA sequencing of iWAT from 3-month-old female +/+ and KI/KI mice under standard housing conditions identified 2,402 differentially expressed genes (DEGs), with 1,144 upregulated and 1,258 downregulated in KI/KI mice (Figure 2B), and samples clustered by genotype (Figure 2C).

Gene Ontology (GO) enrichment analysis associated upregulated DEGs with developmental processes, epithelial morphogenesis, mesenchyme development, Wnt signaling, extracellular matrix (ECM) organization and cell junction assembly, whereas downregulated DEGs were associated with immune responses and lymphocyte activation and differentiation. GO cellular component and molecular function analyses further highlighted alterations in ECM components, cell-matrix interactions and developmental signaling, together with reduced representation of genes associated with mitochondrial respiratory complexes, immune receptor activity and GTPase regulation. Interestingly, terms associated with neuronal development, synaptic organization and neurotrophin receptor activity were also enriched among upregulated DEGs (Figure 2D).

Gene set enrichment analysis (GSEA) using Hallmark, KEGG and WikiPathways databases revealed extensive transcriptional remodeling in KI/KI iWAT (Figure 3 and Supplementary Figure 5). Despite oncogenic HRAS activation, gene sets associated with Ras, MAPK, Rap1 and VEGF signaling and the Hallmark KRAS signaling UP gene set were negatively enriched, whereas KRAS signaling DOWN was positively enriched. These alterations were accompanied by reduced expression of Ras regulators, including GEFs (*Rasgrp1, Rasgrp3, Rasgrp4* and *Rasgrf1*), GAPs (*Rasa2, Rasa3, Rasa4* and *Rasal3*), scaffolding proteins (*Ksr1* and *Ksr2*) and downstream components (*Map2k1, Map2k2* and *Akt2*), potentially reflecting adaptive remodeling of Ras-dependent signaling (Figure 4). Conversely, cell cycle-associated programs and KEGG PI3K-Akt signaling were positively enriched, the latter comprising genes encoding growth factors, receptors, integrins and ECM components.

**Figure 3.**
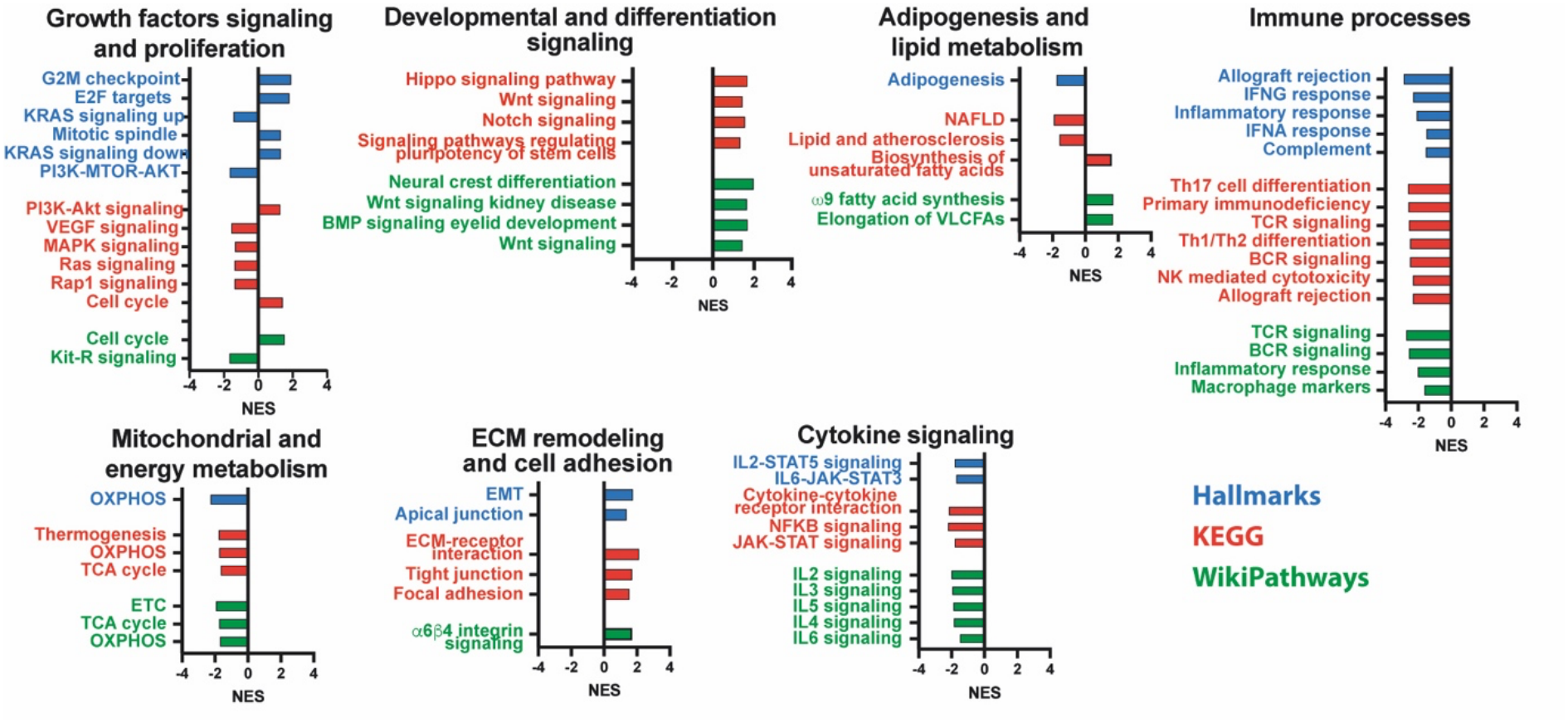
Transcriptomic profiling of inguinal white adipose tissue from Costello syndrome mice reveals extensive alterations in signaling, differentiation and metabolic programs. Gene set enrichment analysis of RNA-sequencing data from 3-month-old female +/+ and KI/KI mice. Selected enriched gene sets from Hallmark (blue), KEGG (red) and WikiPathways (green) are grouped by biological function. Bars represent normalized enrichment scores (NES); positive and negative values indicate enrichment in KI/KI and +/+ iWAT, respectively.

**Figure 4.**
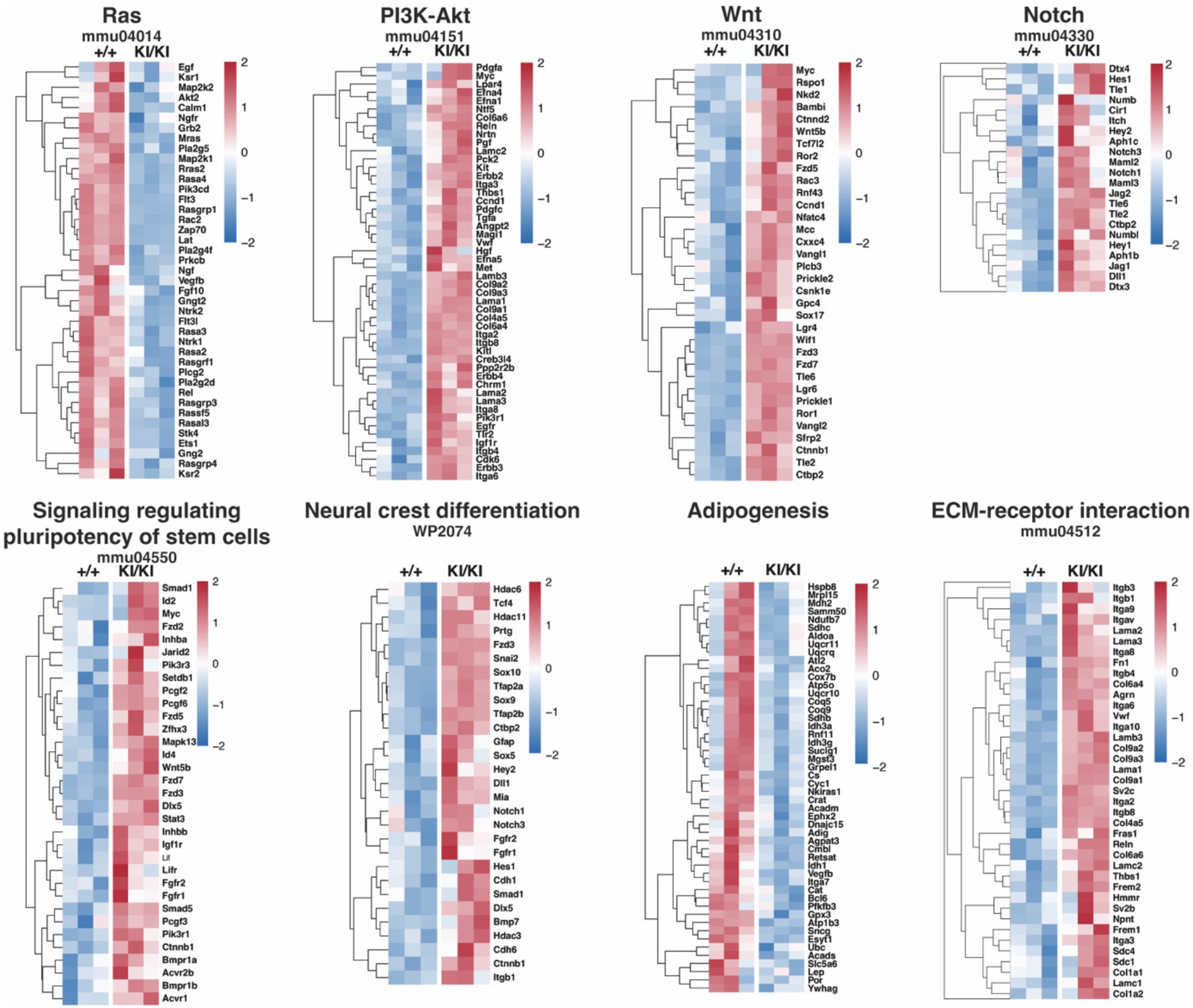
Altered expression of genes associated with growth factor signaling, developmental processes, adipogenesis and extracellular matrix organization in CS iWAT. Heatmaps of selected genes from enriched pathways in 3-month-old female +/+ and KI/KI iWAT: RAS, PI3K-AKT, WNT and Notch signaling, stem cell pluripotency, neural crest differentiation, adipogenesis and ECM-receptor interaction. Columns represent biological replicates (n=3 per genotype) and rows represent hierarchically clustered genes. Blue and red indicate lower and higher relative expression, respectively.

Developmental and cell fate-associated gene sets, including Hippo, Wnt and Notch signaling, stem cell pluripotency and neural crest differentiation, were positively enriched (Figure 3). Alterations in Wnt signaling involved canonical and noncanonical components (*Wnt5b, Fzd3, Fzd5, Fzd7, Ror1, Ror2, Rspo1, Ctnnb1* and *Tcf7l2*), planar cell polarity (*Vangl1, Vangl2, Prickle1* and *Prickle2*) and regulatory mechanisms (*Wif1, Sfrp2, Rnf43* and *Nkd2*). Notch receptors (*Notch1* and *Notch3*), ligands (*Jag1, Jag2* and *Dll1*) and downstream targets (*Hes1, Hey1* and *Hey2*) were upregulated. Alterations in BMP, activin and FGF signaling further indicated remodeling of differentiation-associated networks (Figure 4). The neural crest differentiation signature included increased expression of developmental transcription factors (*Sox9, Sox10, Tfap2a, Tfap2b* and *Snai2*) and the glial-associated marker *Gfap* (Figure 4). Together with neuronal and synaptic GO enrichment (Figure 2D), these findings raise the possibility of altered nerve-associated cellular populations or neuro-adipose interactions.

In contrast to developmental signaling, the Hallmark adipogenesis gene set was negatively enriched, including genes associated with adipocyte identity and function (*Lep, Adig* and *Retsat*), lipid metabolism and mitochondrial oxidative metabolism (Figures 3 and 4). Oxidative phosphorylation, the tricarboxylic acid (TCA) cycle, electron transport chain and thermogenesis were negatively enriched across pathway databases, suggesting altered mitochondrial metabolic homeostasis that may affect energy production and provision of biosynthetic intermediates. Conversely, positive enrichment of unsaturated fatty acid biosynthesis, ω-9 fatty acid synthesis and very-long-chain fatty acid elongation indicated selective rather than generalized suppression of lipid metabolism.

Gene sets associated with ECM organization and cell-matrix interactions, including epithelial-mesenchymal transition (EMT), ECM-receptor interaction, focal adhesion, tight junction and integrin signaling, were positively enriched (Figure 3). These alterations involved increased expression of collagens (*Col1a1, Col1a2, Col9a1, Col9a2, Col9a3, Col4a5, Col6a4* and *Col6a6*), laminins (*Lama1, Lama2, Lama3, Lamb3, Lamc1* and *Lamc2*), additional ECM components (*Fn1, Reln, Agrn* and *Thbs1*) and several integrin subunits (Figure 4).

CIBERSORTx-based transcriptomic deconvolution (53) indicated increased relative representation of mammary epithelial cells, most likely originating from the mammary gland ductal network embedded within the inguinal fat pad (54,55,66), together with reduced representation of NK cells and dendritic cells (Supplementary Figure 6). The estimated relative abundance of adipose stromal and progenitor cells (ASPCs) (54,55,66) was also reduced, potentially implicating alterations in adipose tissue maintenance. The increased mammary epithelial signature is consistent with mammary gland hyperplasia, enhanced ductal branching and alveolar proliferation previously described in this CS mouse model (28). Notably, mammary ductal epithelial cells regulate adipose tissue thermogenesis by restricting cold-induced UCP1 expression in neighbouring adipocytes through sympathetic stimulation-induced secretion of lipocalin 2 (LCN2) (66).

Finally, consistent with GO analyses, immune- and cytokine-associated gene sets were negatively enriched across all three pathway databases, including inflammatory and interferon responses, complement, T- and B-cell receptor signaling, macrophage-associated signatures, NF-κB, JAK-STAT and interleukin-associated pathways (Figure 3). These findings suggest alterations in the abundance and/or transcriptional activity of adipose tissue-resident immune cells.

These data reveal extensive remodeling of developmental signaling and ECM organization, accompanied by reduced adipocyte-associated metabolic and immune signatures, suggesting that reduced adipose tissue mass in CS involves broader alterations in adipocyte function, differentiation and the tissue microenvironment rather than impaired lipid accumulation alone.

### Constitutive HRAS activation enhances stress-induced inguinal white adipose tissue *browning*

Given the reduced adiposity in CS and other RASopathies and increased resting energy expenditure in CS (23,26,42,67), we investigated whether constitutive HRAS activation promotes WAT browning, characterized by multilocular lipid droplets and elevated UCP1 expression (47,62–64).

Immunohistochemical analysis of iWAT from 5-month-old female and male mice and 15-month-old females revealed a moderate increase in UCP1-positive adipocytes in CS mice compared with age-matched controls, with UCP1 positivity increasing with age (Supplementary Figure 7). Despite these changes, 5-month-old CS mice displayed no obvious alterations in adipocyte morphology or size (Supplementary Figure 3A). While BAT morphology was comparable between genotypes at 5 months (Supplementary Figure 3B), at 15 months WT mice exhibited enlarged lipid droplets, consistent with age-associated BAT whitening (71), whereas CS mice retained predominantly multilocular adipocytes with smaller lipid droplets (Supplementary Figure 3C). These observations suggest impaired lipid accumulation and/or attenuated age-associated BAT whitening in CS mice.

Expression analysis of the thermogenesis-associated genes *Ucp1* and *Pgc1α* (72) revealed no consistent increase under basal conditions. In females, *Pgc1α* expression was consistently reduced, reaching significance at 3 months, whereas 18-month-old males exhibited significantly increased *Pgc1α* expression and a pronounced, but highly variable increase in *Ucp1* expression (Supplementary Figure 8), indicating age- and sex-dependent transcriptional remodeling.

Given the modest browning observed under basal conditions, we investigated whether physiological stress could amplify this phenotype. Our long-term studies suggest that reduced lifespan in CS mice may be associated with premature aging-like features, also observed in adult CS patients (20). We therefore analyzed iWAT from mice subjected to a skin wound-healing assay designed to assess regenerative capacity as a readout of premature aging (Figure 5A). Wounded CS mice exhibited reductions in body weight and iWAT mass compared with wild type controls (Figure 5B), smaller adipocytes (Figure 5C), and a marked increase in UCP1-positive cells accompanied by multilocular lipid droplets, indicative of pronounced WAT browning (Figure 5D).

**Figure 5.**
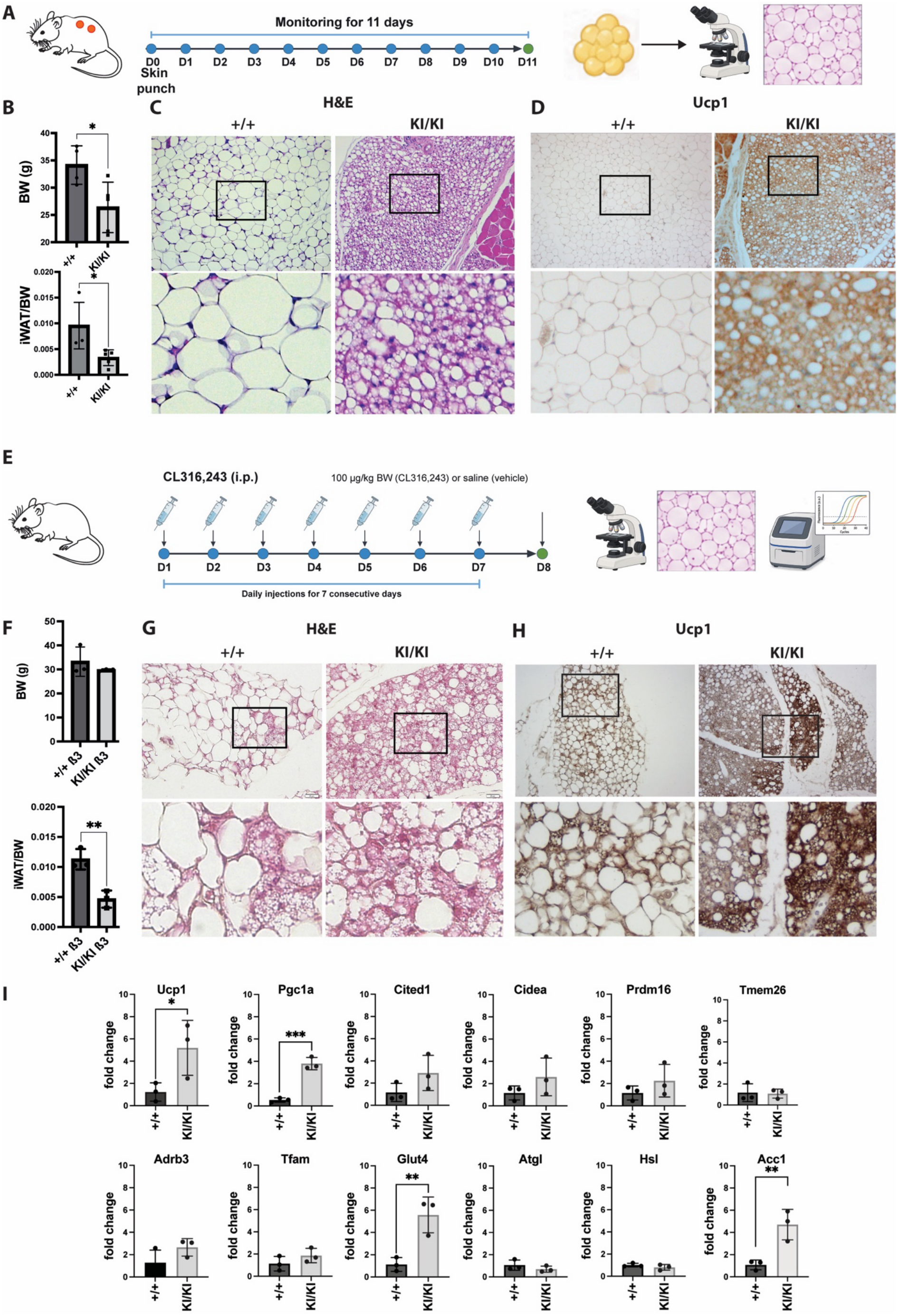
Constitutive HRAS activation enhances wound- and β3-adrenergic-induced iWAT *browning* in CS mice. **(A)** Skin wound-healing experimental workflow and **(B)** body weight and iWAT mass of +/+ and KI/KI 12-month-old males following wounding (n=4-5). **(C)** Representative H&E-stained iWAT sections and **(D)** UCP1 immunohistochemistry following wounding. **(E)** β3-adrenergic agonist treatment workflow and **(F)** body weight and iWAT mass following CL316,243 treatment in 6-month-old males (n=3). **(G)** Representative H&E-stained iWAT sections and **(H)** UCP1 immunohistochemistry following treatment. **(I)** qPCR analysis of selected browning- and metabolism-associated genes following CL316,243 treatment. Relative gene expression was normalized to *Hprt* and *Tbp*. Data are presented as mean ± SD; unpaired two-tailed t-tests; *P<0.05, **P<0.01, ***P<0.001.

To further investigate thermogenic remodeling, mice were treated with the selective β3-adrenergic receptor (β3-AR) agonist CL316,243, an established inducer of iWAT browning and thermogenesis (Figure 5E) (73). Following β3-adrenergic stimulation, CS mice exhibited reduced relative iWAT mass compared with similarly treated wild type controls (Figure 5F), smaller multilocular adipocytes (Figure 5G), and a robust increase in UCP1 staining throughout the tissue (Figure 5H). Thus, CS iWAT exhibits modest basal browning but enhanced thermogenic remodelling following physiological stress and β3-adrenergic stimulation.

### Gene expression analyses in CS iWAT subjected to β3-adrenergic receptor agonist CL316,243

β3-AR signaling promotes adaptive thermogenesis (74,75) through the cAMP-PKA-p38 MAPK pathway (70–73). We therefore analyzed a panel that included markers of thermogenesis (*Ucp1*), mitochondrial biogenesis and oxidative metabolism (*Pgc1α* and *Tfam*), beige adipocyte differentiation and identity (*Prdm16, Cidea, Cited1* and *Tmem26*), β3-adrenergic responsiveness (*Adrb3*), and metabolic processes associated with thermogenic remodeling, including glucose uptake (*Glut4*), intracellular lipid mobilization (*Atgl* and *Hsl*), and de novo fatty acid synthesis (*Acc1*) (Figure 5I) (62,69–71,75).

Following CL316,243 administration, the expression of *Ucp1* and *Pgc1α* was significantly increased in CS mice compared with similarly treated WT controls. Although the expression of *Cited1, Cidea, Prdm16, Adrb3* and *Tfam* tended to be higher in CS mice, these differences did not reach statistical significance. No substantial changes were observed in the expression of *Tmem26, Atgl* or *Hsl*. Interestingly, CS iWAT also exhibited significantly increased expression of *Glut4* and *Acc1*, indicating concomitant transcriptional remodeling of pathways associated with glucose uptake and de novo fatty acid synthesis and further suggesting a metabolic adaptation to support the increased substrate turnover associated with adipose tissue browning (76–78). Together with the histological observations and increased UCP1 signals, these findings suggest a more pronounced thermogenic remodeling of CS iWAT following β3-adrenergic stimulation.

## Discussion

Impaired postnatal growth and failure to thrive in CS, often despite adequate nutritional support, have been associated with increased body size-adjusted resting energy expenditure and altered glucose and lipid metabolism (23,85). Reduced adiposity, increased energy expenditure and resistance to diet-induced obesity occur in NSML-associated *Ptpn11* mice (26). Similarly, *Hras^G12S^* mice resist high-fat diet-induced obesity and exhibit impaired hepatic fatty acid oxidation during fasting (27). Extending previous observations of reduced mammary gland adipose tissue and adiposity alterations in other tissues than WAT originally described in *Hras^G12V^* mice (28), our findings reveal progressive WAT loss, altered metabolic gene expression and enhanced stress-induced browning.

The transcriptional changes in iWAT do not support a uniform block in adipocyte differentiation. Major transcriptional regulators, including *Pparγ*, *Chrebp* and *Srebp1c*, were not consistently downregulated, whereas genes involved in lipid metabolism exhibited selective and age-dependent alterations. This is consistent with the context-dependent effects of RAS-MAPK signaling on adipogenesis: ERK1/2 activity is required during defined differentiation stages, whereas sustained MAPK activation can inhibit PPAR*γ* activity and adipogenesis (39,86). Furthermore, increased HRAS abundance following WDR76 loss impairs 3T3-L1 differentiation, whereas HRAS reduction promotes adipogenesis (41). Negative enrichment of RAS- and MAPK-associated gene sets in CS iWAT may reflect adaptive remodeling in response to chronic HRAS activation, analogous to the rescaling of oncogenic RAS described in cancer (87), although altered cellular composition may also contribute.

A prominent transcriptomic feature was the enrichment of Wnt, Notch and Hippo signaling gene sets, accompanied by attenuation of the adipogenesis signature and increased expression of ECM-associated genes. Wnt signaling regulates the balance between adipogenic differentiation and the establishment of structural Wnt-regulated adipose tissue-resident (SWAT) cells, which retain progenitor characteristics and exhibit an ECM-associated transcriptional signature (88,89). Adipocyte-specific Notch activation restricts WAT expansion and induces lipodystrophy, whereas Notch inhibition promotes thermogenic differentiation (90,91). Hippo pathway effectors YAP and TAZ also regulate adipocyte plasticity and ECM remodeling (92). Although their activation status and cellular origin remain unresolved, coordinated alterations in these pathways suggest that constitutive HRAS activation may affect the balance between adipocyte differentiation, metabolic specialization and structural remodeling. Impaired ECM organization and elastic fiber assembly previously documented in CS-derived fibroblasts (93) suggest that altered ECM homeostasis may represent a broader feature of CS.

Leptin was the most consistently altered adipocyte-derived factor, with reduced *Lep* expression across ages and sexes and a trend toward lower circulating leptin, consistent with reduced adipose mass and adipocyte size. Persistent reduction of *Lpl* may additionally limit uptake of circulating triglyceride-derived fatty acids (65). The attenuated adipogenesis signature was accompanied by reduced expression of genes associated with oxidative phosphorylation, the TCA cycle and thermogenesis. Since mitochondria are essential for adipocyte differentiation, metabolic function and tissue expansion (94), these transcriptional alterations may contribute to impaired adipocyte function and lipid storage rather than reflecting increased basal thermogenesis.

Following skin injury, CS mice exhibited lower body weight and iWAT mass than controls, accompanied by smaller, multilocular, UCP1-positive adipocytes. Sympathetic activation and WAT browning have been described after severe burns or surgical injury in mice and humans (95,96). Although considerably milder, our wound-healing model similarly revealed an enhanced susceptibility to thermogenic remodeling. Direct β3-adrenergic stimulation with CL316,243 similarly induced pronounced multilocular morphology, increased UCP1 staining and elevated *Ucp1* and *Pgc1α* expression in CS mice. Besides activating cAMP-PKA and p38 MAPK signaling (79), β3-AR activation can recruit SRC and EGFR to activate ERK1/2, while ERK2-mediated phosphorylation of β3-AR can enhance adipocyte lipolysis (97). Constitutive HRAS activation may therefore alter the threshold or magnitude of adrenergic responsiveness, although direct analysis of ERK1/2, p38 and PKA signaling is required. Increased *Glut4* and *Acc1* expression is consistent with thermogenic remodeling, since chronic β3-adrenergic stimulation can simultaneously promote lipolysis, fatty acid oxidation, triglyceride turnover and de novo lipogenesis (82).

An unexpected finding was the enrichment of neuronal and synaptic GO terms and neural crest differentiation-associated genes, including the Schwann cell-associated markers *Sox10* and *Gfap*. Schwann cells are increasingly recognized as regulators of adipose tissue innervation and plasticity (98). Sustained RAS-RAF-ERK1/2 activation promotes Schwann cell dedifferentiation, while impaired BMP7-dependent signaling in Schwann cells induces MEK1/2-ERK1/2-dependent dedifferentiation and disrupts sensory and sympathetic innervation of BAT (99,100). Reduced immune-associated transcriptional signatures may also be relevant, since adipose tissue-resident macrophages regulate local norepinephrine availability (101). Together with elevated catecholamine metabolites reported in CS patients (102), these findings raise the possibility of altered neuro-adipose and neuroimmune interactions. However, neither altered innervation nor increased endogenous sympathetic activity can be established from our data.

Similar mechanisms may operate during cancer-associated cachexia, where WAT browning contributes to increased energy expenditure and tissue wasting (103,104). Tumor-driven immune signaling can increase sympathetic activity and local catecholamine production, promoting β-adrenergic activation, browning and adipose atrophy (105). Early adipose wasting has also been demonstrated in inducible *Kras^G12D^*-driven lung cancer (104). Although CS is not a cachectic disorder, cancer-associated wasting and lifelong germline HRAS activation may converge on mechanisms involving sympathetic signaling, energy expenditure and adipose mobilization.

Notably, elevated catecholamine metabolites have been reported in CS even in the absence of catecholamine-producing tumors (102). Although these findings do not establish chronically elevated circulating catecholamines, they suggest altered catecholamine metabolism or adrenergic physiology. Together with the exaggerated β3-adrenergic stimulation in CS mice, these observations raise the possibility that altered adrenergic signaling contributes to progressive adipose depletion.

Premature-aging features, including skin and hair changes and osteopenia/osteoporosis, have also been described in CS patients (20,21). Whether inflammation, senescence-associated signaling or altered sympathetic activity contributes to the age-dependent phenotype remains unresolved. Impaired body weight gain and age-associated reductions in adipose mass in *Hras^G12V^* mice occur alongside shortened lifespan, contrasting with the longevity-associated lean phenotype observed in several dietary-restriction and long-lived mouse models. However, the relationship between body weight and lifespan depends on genetic background, nutritional state and the mechanism underlying weight loss (106,107). Maintenance of body weight and late-life adiposity has recently been positively associated with lifespan in genetically diverse mice (108). Thus, reduced adiposity in *Hras^G12V^* mice appears more consistent with progressive depletion of metabolic reserves than with a beneficial caloric-restriction-like response.

Protein prenylation may provide a therapeutic link between HRAS signaling and adipose tissue remodeling. Mevalonate pathway inhibition suppresses WAT browning through impaired geranylgeranylation of small GTPases and altered YAP/TAZ signaling (109). In CS, farnesylation is particularly relevant because HRAS depends on farnesyltransferase-mediated membrane targeting. We previously demonstrated that Tipifarnib reduces HRAS membrane localization and MAPK signaling and partially rescues *Hras^G12S^*- and *Hras^G12V^*-induced osteoblast defects (110). Together with its clinical activity in HRAS-mutant cancers (111), these findings provide a rationale for investigating whether pharmacological HRAS targeting, potentially combined with MEK1/2 inhibition, ameliorates adipose tissue dysfunction in CS.

Systemic *Hras^G12V^* expression limits our ability to distinguish adipocyte-autonomous effects from sympathetic or endocrine influences. Bulk RNA sequencing likewise cannot distinguish altered cellular composition from transcriptional changes within cells. Multilocular morphology and increased UCP1 expression indicate browning, but do not establish increased whole-body energy expenditure that may be clarified by indirect calorimetry, measurements of food intake and sympathetic activity, and adipocyte-specific manipulation of *Hras*. Homozygosity and the targeted allele design in mouse may accentuate the adipose phenotype, limiting extrapolation to individuals with CS, who typically carry heterozygous *HRAS* mutations.

Together, we showed that CS *Hras^G12V^* mice exhibited age-associated adipose depletion and pronounced iWAT browning following skin injury or β3-adrenergic stimulation. Altered interactions between HRAS/MAPK and adrenergic signaling may contribute to impaired adipose tissue homeostasis, reduced body weight gain and failure to thrive in CS.

**Figure 6.**
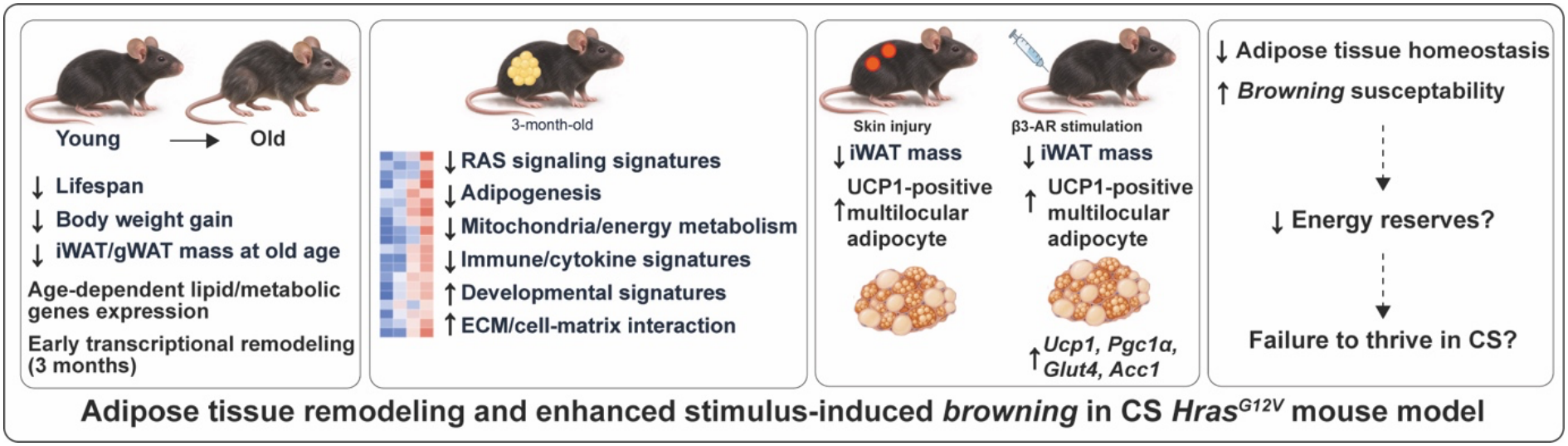
Proposed model of altered adipose tissue homeostasis in CS *Hras^G12V^* mouse model. Constitutive HRAS activation is associated with reduced lifespan, impaired body weight gain, progressive adipose tissue loss and transcriptional remodeling. Skin injury and β3-adrenergic stimulation enhance iWAT browning and adipose tissue depletion, potentially contributing to failure to thrive in CS.

## Acknowledgments

We thank the staff of the animal facilities at the Leibniz Institute on Aging (Jena, Germany) and Ulm University (Germany) for animal husbandry and care. We gratefully acknowledge the in house technical assistance provided with multiplex metabolic hormone measurements, β3-adrenergic agonist administration and plasma metabolic fuel measurements.

## Authors contribution

Miray Fidan Assfalg: Investigation (lead), formal analysis, writing - review and editing. Saravanakkumar Chennappan: Investigation, formal analysis, writing - review and editing. Ion Cristian Cirstea: Conceptualization, methodology, formal analysis, supervision, visualization, funding acquisition, writing - original draft, writing - review and editing. All authors approved the final manuscript.

## Ethics statement

All animal experiments were approved by the local animal welfare authorities: TLV Thüringen (Germany) license no. 03-015/14 and Regierungspräsidium Tübingen (Germany) license no. 1401.

## Data availability

The data supporting the findings of this study are available in the article and its supplementary materials or from the corresponding author upon reasonable request.

## Supplementary figures

**Supplementary figure 1.**
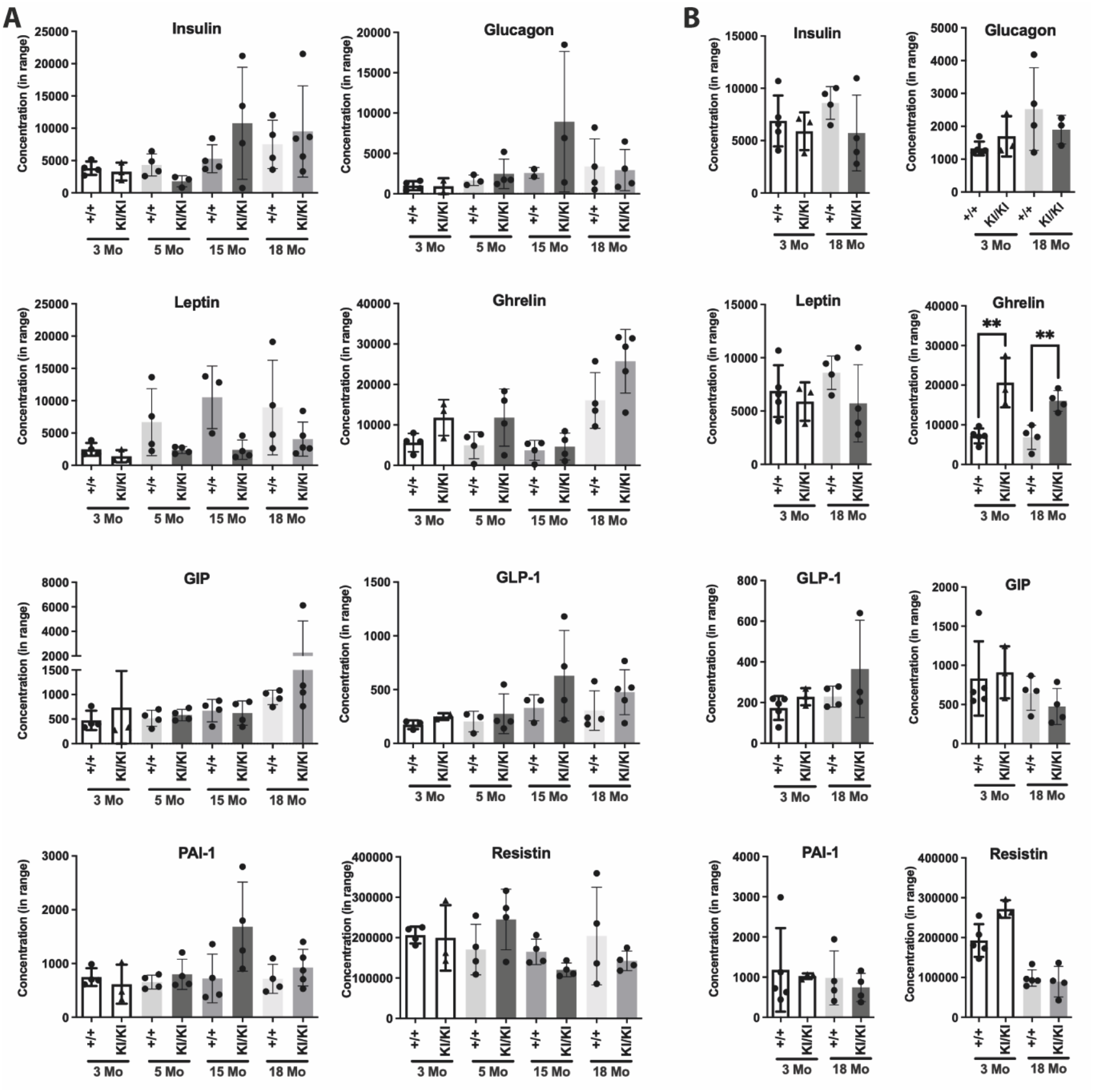
Circulating metabolic hormones and adipokines in CS mice. **A.** Plasma levels of insulin, glucagon, leptin, ghrelin, glucose-dependent insulinotropic polypeptide (GIP), glucagon-like peptide-1 (GLP-1), plasminogen activator inhibitor-1 (PAI-1), and resistin were measured in wild type (+/+) and Costello syndrome (KI/KI) mice at 3, 5, 15, and 18 months of age using Bio-Plex immunoassays. **B.** Comparative analysis of the same metabolic hormones and adipokines in 3- and 18-month-old +/+ and KI/KI mice. Ghrelin levels were significantly increased in KI/KI mice at both 3 and 18 months of age. Individual data points represent single animals, and bars indicate group means with the corresponding variability. Each symbol represents an individual mouse. **P < 0.01.

**Supplementary figure 2.**
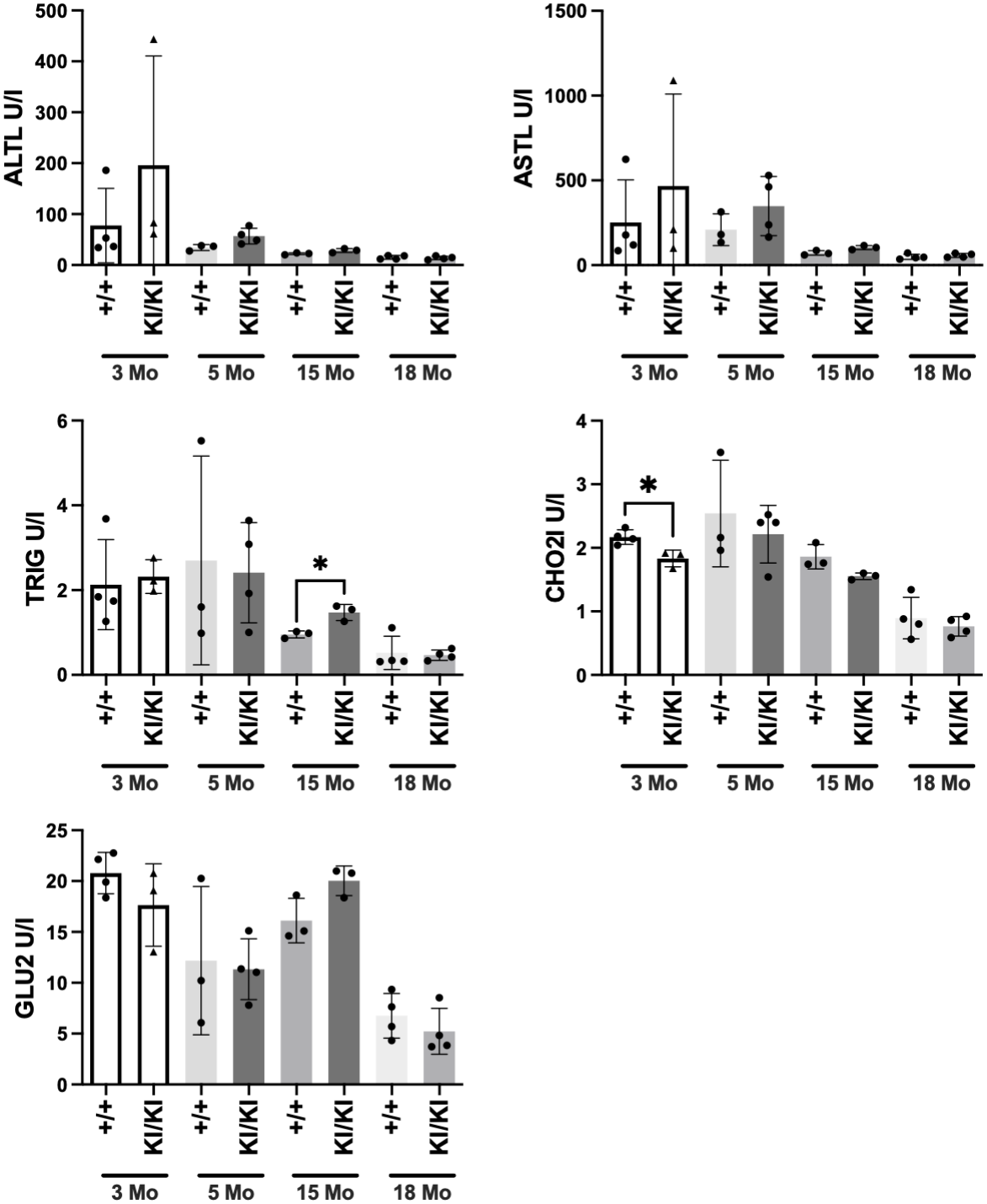
Circulating metabolic fuels and liver health-associated parameters in CS mice. Plasma levels of alanine aminotransferase (ALT), aspartate aminotransferase (AST), triglycerides, cholesterol, and glucose were measured in wild type (+/+) and Costello syndrome (KI/KI) mice at 3, 5, 15, and 18 months of age using a Cobas clinical chemistry analyzer. Individual data points represent single animals, and bars indicate group means with the corresponding variability. Each symbol represents an individual mouse. Significant differences between genotypes are indicated by asterisks. *P < 0.05.

**Supplementary figure 3.**
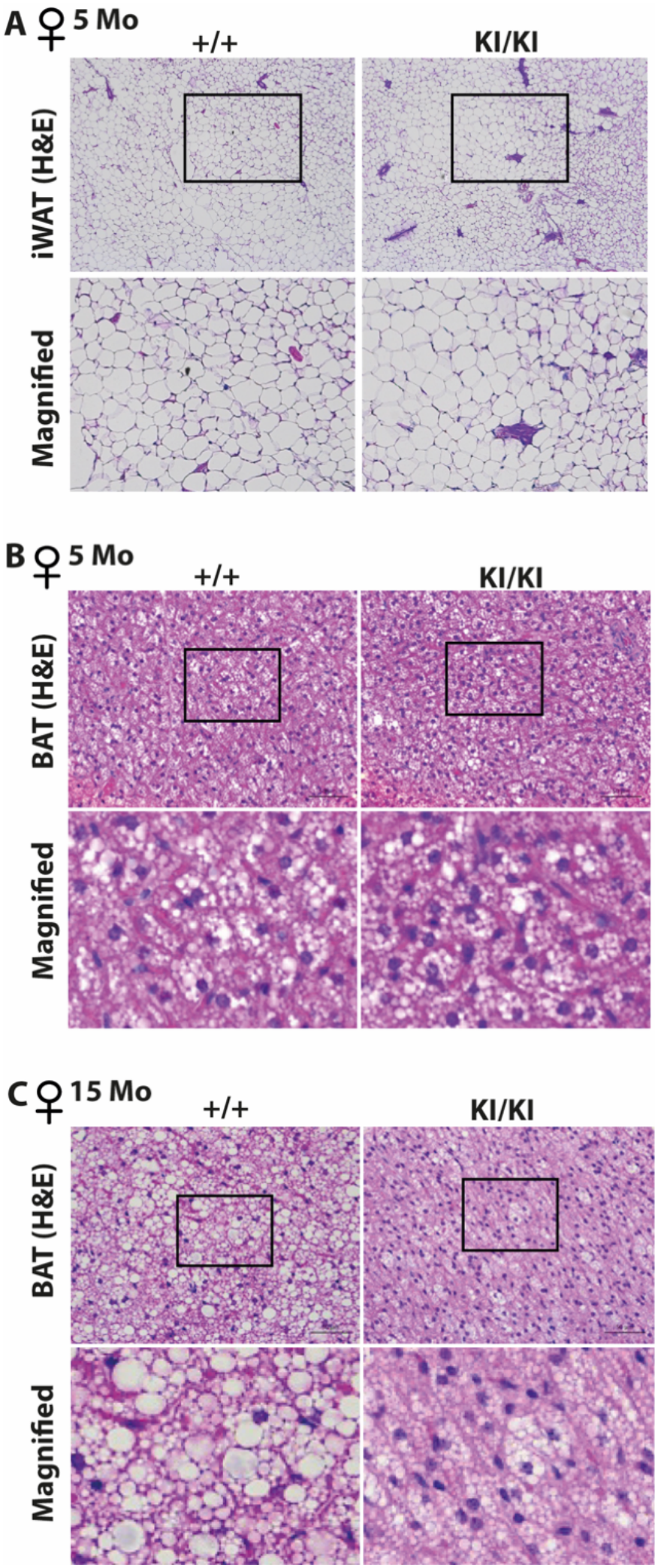
Histological analysis of the inguinal adipose tissue (iWAT) (A) and brown adipose tissue (BAT) (B-C) in samples collected from 5-month-old (A-B) and 15-month-old (C) CS females. Representative hematoxylin and eosin (H&E)-stained sections of inguinal white adipose tissue (iWAT) **(A)** and brown adipose tissue (BAT) **(B-C)** collected from 5-month-old (A-B) and 15-month-old (C) female wild-type (+/+) and homozygous CS (KI/KI) mice. Boxed regions in the upper images of each panel are shown at higher magnification below.

**Supplementary figure 4.**
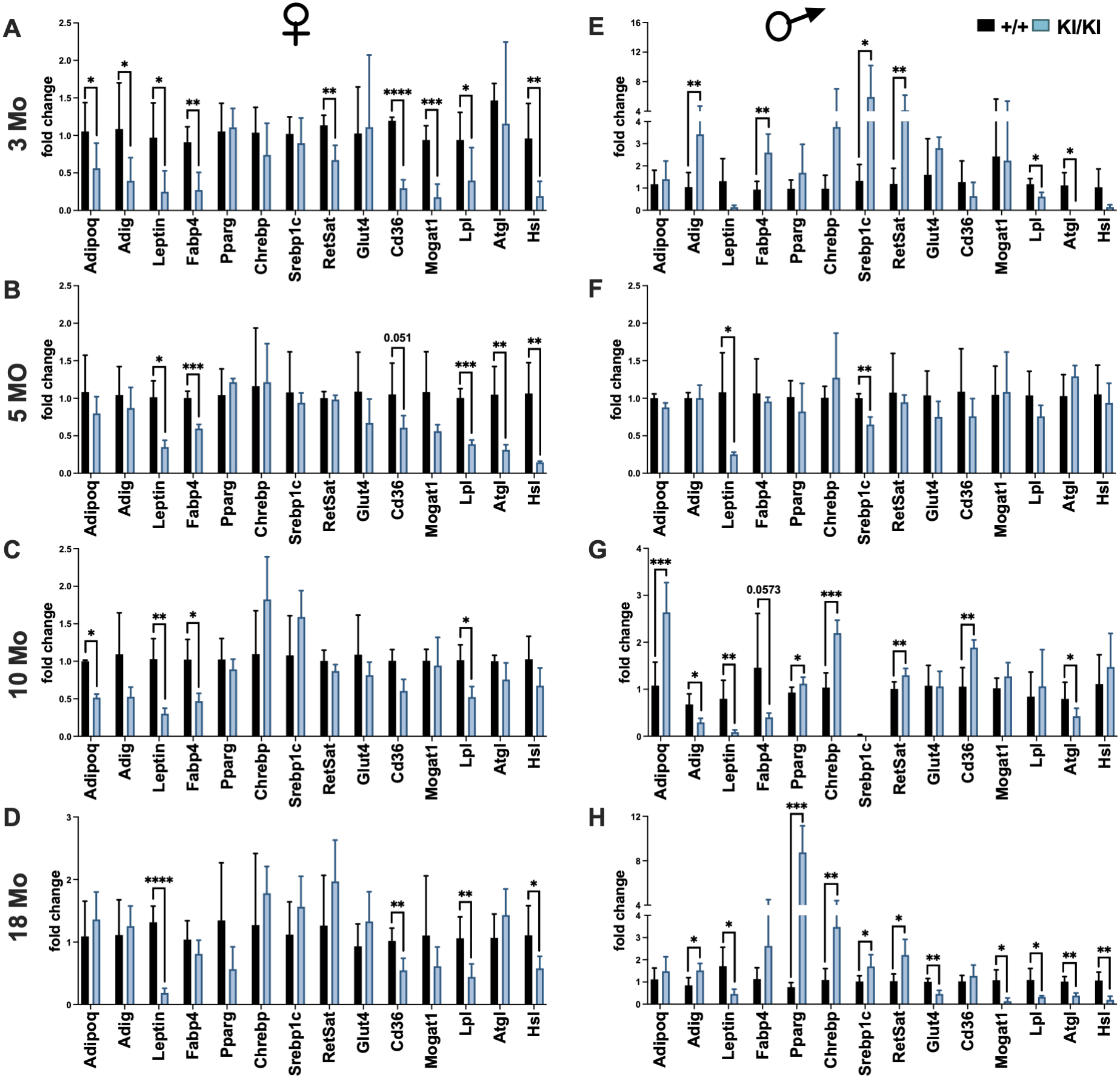
Age- and gender-related differences in gene expression in CS iWAT. Expression of adipogenesis-, lipogenesis-, and lipolysis-related genes in CS mice iWAT collected from 3-(n=3/5), 5 (n=3/3)-, 10-(n=3/3), 18-month-old (n=5/5) females **(A-D)** and 3-(n=6/3), 5-(n=3/3), 10-(n=4/4) and 18-month-old (n=5/3) males **(E-H),** respectively. Fold change of relative gene expression to *Hprt* and *Tbp* measured via qPCR. Data are shown here mean ±SD. Statistical analysis was performed by t-test. *p<0.05; **p<0.01; ***p<0.001.

**Supplementary figure 5.**
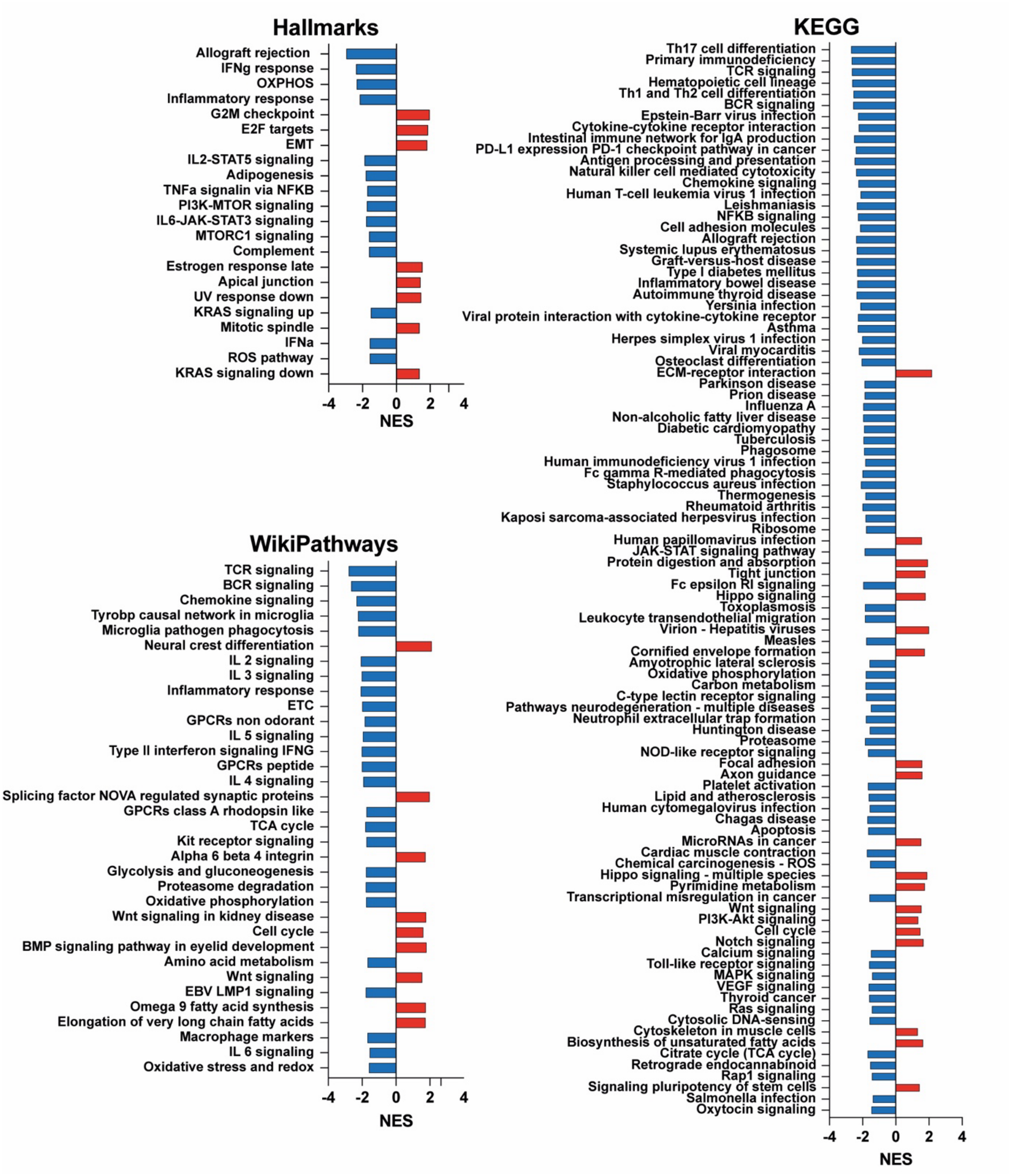
Comprehensive gene set enrichment analysis of the iWAT transcriptome in CS mice. Gene set enrichment analysis (GSEA) of differentially ranked genes from iWAT of 3-month-old female *Hras*^KI/KI^ mice compared with WT controls, using the Hallmark, KEGG and WikiPathways databases. Horizontal bars represent normalized enrichment scores (NES), with positive (red) and negative (blue) values indicating enrichment in CS and WT mice, respectively. Selected pathways from these analyses are presented in Figure 3.

**Supplementary figure 6.**
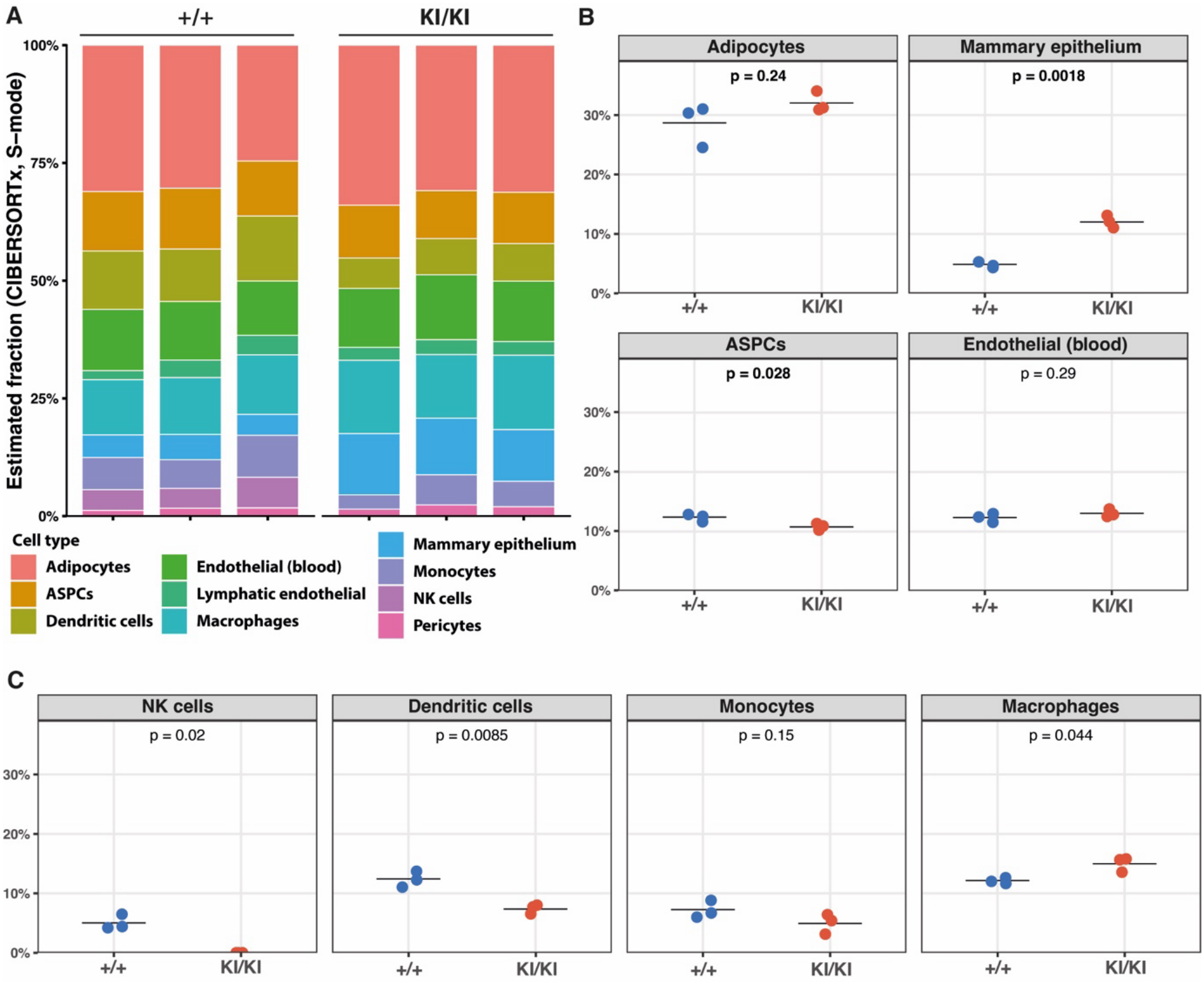
Transcriptomic deconvolution of the cellular composition of iWAT in CS mice. **(A)** Relative fractions of the major cell populations in iWAT from wild-type (+/+) and homozygous *Hras* knock-in (KI/KI) mice, estimated from bulk RNA-seq data using CIBERSORTx with S-mode batch correction. Each stacked bar represents an individual biological sample. **(B)** Estimated relative fractions of adipocytes, mammary epithelial cells, adipose stem and progenitor cells (ASPCs), and blood vascular endothelial cells. **(C)** Estimated relative fractions of selected immune cell populations, including natural killer (NK) cells, dendritic cells, monocytes, and macrophages. Each dot represents an individual mouse, and horizontal lines indicate group means (n = 3 per genotype). Exact p values are indicated in the respective panels.

**Supplementary figure 7.**
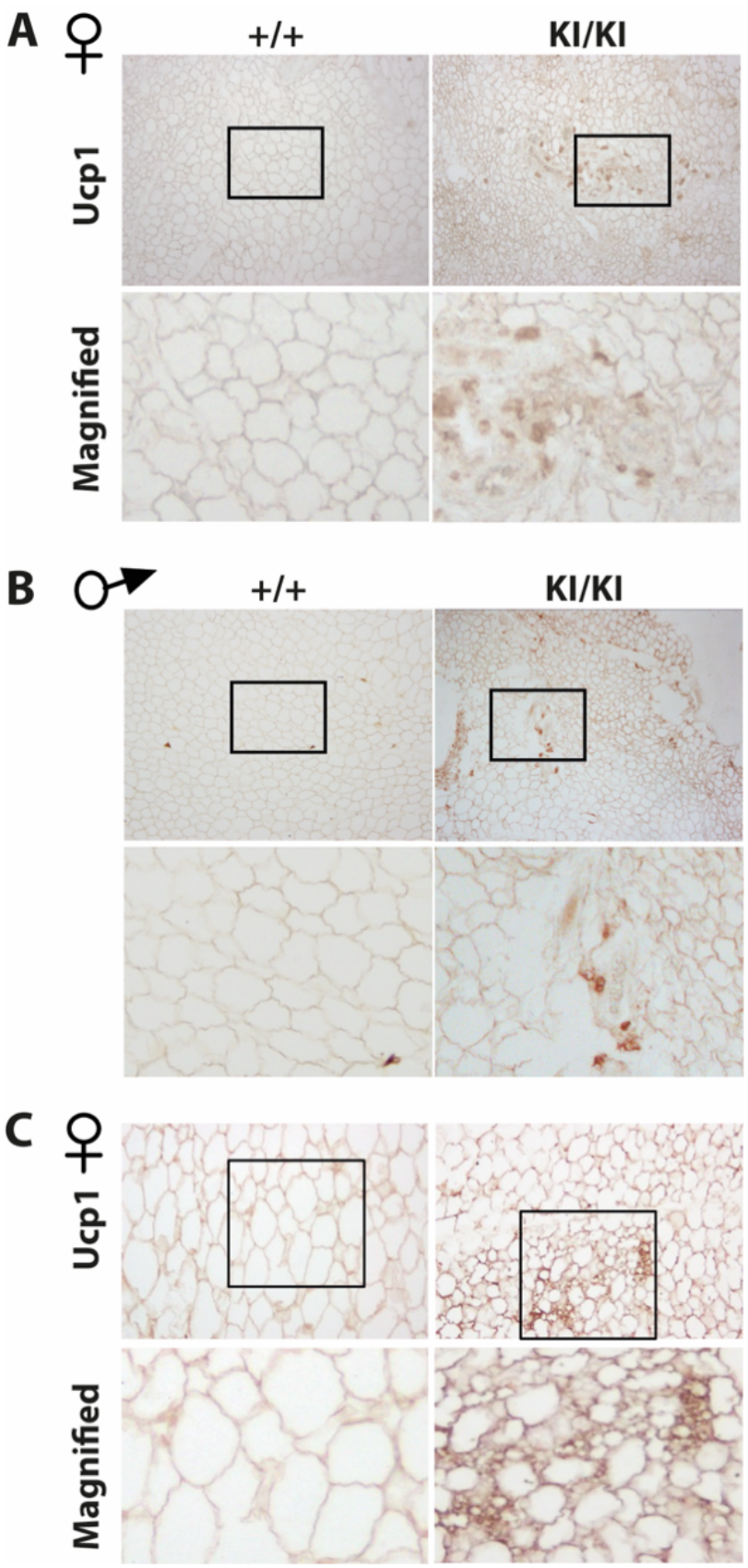
Ucp1 staining in iWAT of CS mice. Representative images of Ucp1 immunohistochemical staining in iWAT sections obtained from 5-month-old females (A) and male (B), and 15-month-old females (C) wild-type (+/+) and CS (KI/KI) mice. Boxed regions in the upper images of each panel are shown at higher magnification below.

**Supplementary figure 8.**
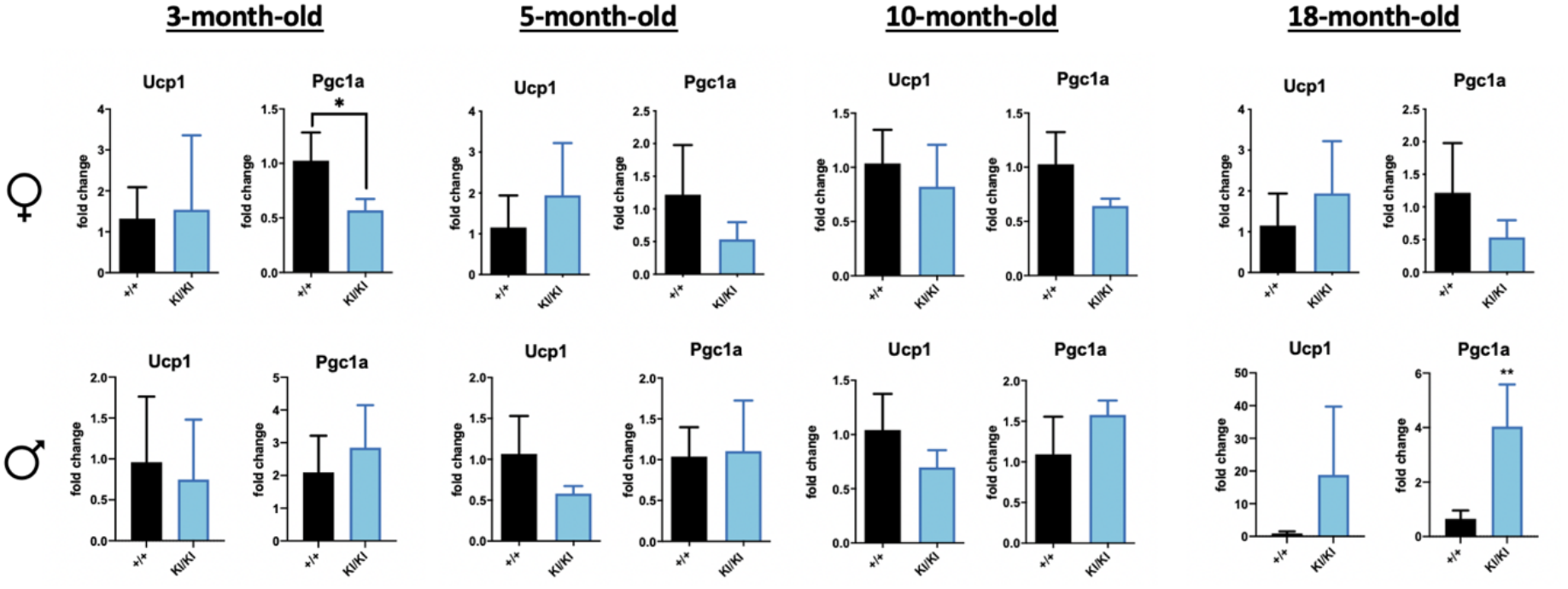
Age- and sex-dependent expression of thermogenesis-associated genes in iWAT of CS mice under basal conditions. Relative expression of *Ucp1* and *Pgc1α* was analyzed by qPCR in iWAT collected from 3-(n=3/5), 5 (n=3/3)-, 10-(n=3/3), 18-month-old (n=5/5) females and 3-(n=6/3), 5-(n=3/3), 10-(n=4/4) and 18-month-old (n=5/3) males WT (+/+) and CS (KI/KI) mice. Fold change of relative gene expression to *Hprt* and *Tbp* measured via qPCR. Data are shown here mean ±SD. Statistical analysis was performed by t-test. *p<0.05; **p<0.01; ***p<0.001.

**Supplementary Figure 9.**
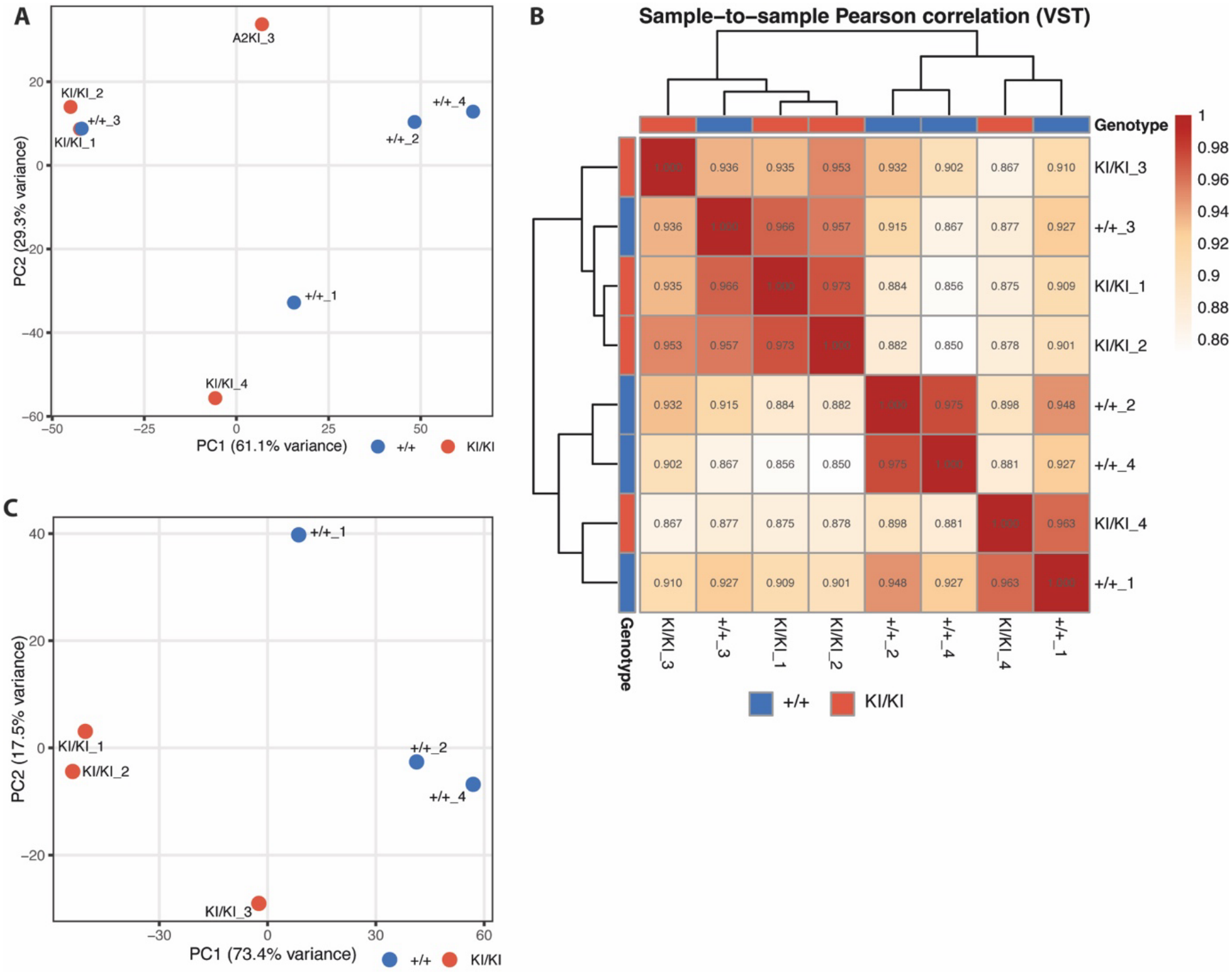
Principal component and sample correlation analyses of iWAT RNA-seq data. **(A)** Principal component analysis (PCA) of variance-stabilized counts from 3-month-old female WT (+/+) and CS (KI/KI) mice (n = 4 per genotype). PC1 and PC2 accounted for 61.1% and 29.3% of the total variance, respectively. **(B)** Heatmap of pairwise Pearson correlation coefficients across all eight samples. WT_3 and A2KI_4 showed the highest correlations with A2KI_1 (r = 0.966) and WT_1 (r = 0.963), respectively. **(C)** PCA following exclusion of WT_3 and A2KI_4 (n = 3 per genotype). PC1 and PC2 accounted for 73.4% and 17.5% of the total variance, respectively. Each point represents an individual mouse.

